# Subtherapeutic fenbendazole treatment rapidly selects for the F200Y variant of the *isotype-1 beta-tubulin* gene in *Haemonchus contortus*

**DOI:** 10.64898/2026.12.15.774300

**Authors:** Etta S. Schaye, Robyn E. Tanny, Elizabeth Redman, John S. Gilleard, Leonor Sicalo Gianechini, Erik C. Andersen

## Abstract

The role of variation in the *isotype-1 beta-tubulin* gene in benzimidazole (BZ) resistance is well established. However, resistance levels observed in the field vary among parasite populations with identical beta-tubulin variants, suggesting that additional genes likely contribute to BZ resistance. Efforts to identify uncharacterized BZ resistance loci have focused on comparisons between susceptible and resistant isolates with different geographic and demographic histories, which makes it difficult to discern whether genetic differences are associated with variation in BZ susceptibility. To identify genomic regions involved in BZ resistance, we performed a whole-genome selection scan on an experimentally selected BZ-resistant population of the strongylid parasite *Haemonchus contortus*. A group of 12 goats was infected with the BZ-susceptible *H. contortus* isolate TxPh-2011-S and treated ten times with 5% to 15% of the label dose of fenbendazole (FBZ). Pooled whole-genome sequencing (WGS) was performed before and after each treatment. We found that selection near the *isotype-1 beta-tubulin* locus was detectable after seven subtherapeutic treatments. Further, we found that the canonical F200Y resistance variant increased from undetectable by WGS to 92% frequency after ten subtherapeutic treatments. No additional loci displayed signatures of selection, nor were other canonical resistance variants present. The TxPh-2011-S isolate might lack additional loci that contribute to BZ resistance, or low sequencing coverage and the strong signal of *isotype-1 beta-tubulin* could have limited our power to detect small-effect loci. Our study underscores the importance of variation in the *isotype-1 beta-tubulin* gene in BZ resistance, and the speed with which resistance can be selected by repeated subtherapeutic treatments.

**[HIGHLIGHTS](https://docs.google.com/document/d/1bX2qok2wbz6FG-KU3zE8k6jtGDsLFSXTxe82A21qOFE/edit?tab=t.0)**

**[GRAPHICAL ABSTRACT](https://docs.google.com/document/d/1cJCyAZJwnqKuWC0_QtqLHE5-hmGqMOtPy9MLk9t_lv4/edit?tab=t.0)**

**[SUPPLEMENTARY MATERIAL](https://docs.google.com/document/d/1rzQgTh_yskZvRTjthqFJ1iTJoHAg92_QZ-KmRIwWJck/edit?tab=t.0)**

## 1. INTRODUCTION

Parasitic helminths cause substantial morbidity in humans, livestock, and companion animals worldwide (Kotze et al., 2020). Control of these infections depends on three major classes of anthelmintics: benzimidazoles (BZs), macrocyclic lactones, and nicotinic acetylcholine receptor agonists and antagonists. The evolution of anthelmintic resistance has outpaced the development of new treatments, which are rarely discovered and slow to reach the market. Therefore, we must understand how resistance develops to preserve the efficacy of existing compounds. Resistance to BZs is best characterized in *Haemonchus contortus*, a parasite of goats and sheep that causes acute disease and substantial annual production losses (Emery et al., 2016; Gilleard, 2013). BZs bind beta-tubulin and inhibit microtubule polymerization, which delays animal development and causes death. Several substitutions in *H. contortus* isotype-1 beta-tubulin (F167Y, E198A, E198I, E198K, E198L, E198V, and F200Y) are associated with BZ resistance, as is a rare premature stop variant (E198Stop). Orthologous substitutions of all alleles mentioned above confer resistance in an otherwise sensitive *Caenorhabditis elegans* genetic background (Dilks et al., 2020, 2021; Hahnel et al., 2018; Kitchen et al., 2019).

Despite their prevalence, beta-tubulin variants do not fully explain resistance in field parasite populations. *H. contortus* populations with identical beta-tubulin variants vary in their resistance by orders of magnitude (Doyle et al., 2022; Williamson et al., 2011). Other parasitic nematode species have documented resistance, including all three species of poultry ascarids, but lack evidence of resistance-associated beta-tubulin variants (Collins et al., 2025). Therefore, some BZ resistance is likely independent of canonical beta-tubulin variants, but we do not know the biological basis of the residual variation.

The effort to identify new candidate genomic regions and genes involved in BZ resistance has taken two approaches. The first is a candidate gene approach, which evaluates genes with plausible mechanistic roles in resistance, like P-glycoprotein and xenobiotic metabolism genes. The second approach is agnostic and compares BZ-susceptible and BZ-resistant field populations to identify regions of the genome that are differentiated and might therefore be involved in resistance (Sallé et al., 2019; Wit et al., 2022). However, *H. contortus* harbors extremely high levels of genetic diversity, and most variants that differ between isolates are unrelated to BZ resistance. In some cases, the isolates are multidrug resistant and have complex treatment histories, which makes the BZ resistance loci more difficult to disentangle. Another study performed genetic mapping by crossing susceptible and resistant *H. contortus* isolates to the F3 generation, then treating them with an above-label BZ dose, and identifying genomic regions where surviving animals had a higher proportion of alleles from the resistant isolate parent (Doyle et al., 2022). Treating with an above-label dose of BZs selects for highly resistant animals, and animals with marginal increases in resistance might not survive treatment. Non-target-site modifiers of BZ response, like altered gene expression or drug metabolism, have also been implicated from comparisons of susceptible and resistant *H. contortus* isolates (Chen et al., 2025; Matoušková et al., 2018). However, these studies also used only a few independently derived populations, so a precise connection of BZ resistance to these mechanisms cannot be established and has not been validated.

The genomic effects of subtherapeutic BZ treatment remain poorly understood. Anthelmintic underdosing is common because most producers use visual weight estimates rather than quantitative weight measures, and because goats require higher BZ doses than sheep, which are not always used (Fissiha & Kinde, 2021). Susceptible *H. contortus* populations treated with the macrocyclic lactone anthelmintic ivermectin show signatures of selection after just a single subtherapeutic treatment (Coles et al., 2005; McIntyre et al., 2025). A comparable study evaluating the effects of underdosing BZs has not been performed. Here, we characterize the genome-wide effects of subtherapeutic fenbendazole treatment in a susceptible isolate that has been made resistant by drug selection. Because the population is derived from a single, susceptible isolate, multi-drug resistance and demography are reduced as confounders. We show that a genomic region on chromosome 1 containing *isotype-1 beta-tubulin* is under strong selection, and that the F200Y variant rises in frequency quickly after BZ selection.

## 2. MATERIALS AND METHODS

### 2.1 History of TxPh-2011-S isolate

The TxPh-2011-S isolate of *H. contortus* was isolated from a pronghorn antelope in 2011 by Dr. Tom Craig at Texas A&M University and was established in goats at Texas A&M University. The isolate was maintained in both sheep and goats at the University of Georgia beginning in 2017 and is currently housed at Louisiana State University. The TxPh-2011-S isolate was confirmed to be 100% *H. contortus* by deep amplicon sequencing of the Internal Transcribed Spacer 2 (ITS2) region (Avramenko et al., 2015). DNA was isolated from four replicates of a single sample, each containing approximately 1250 third-stage larvae (L3) that were stored in 70% ethanol. All four replicates were confirmed to be 100% *H. contortus*, and eight amplicon sequence variants (ASVs) were identified and mapped to the *H. contortus isotype-1 beta-tubulin* reference sequence. The resistance-associated F200Y variant was detected at low frequency (mean=1.9%), and codons 167 and 198 showed the reference BZ-susceptible genotype in 100% of the reads.

### 2.2 Experimental design

A field trial was conducted between June 2022 and November 2023 in compliance with the Institutional Animal Care and Use Committee (IACUC) guidelines under the Animal Use Protocol (AUP) A2022 06-017-Y1-A3. In June 2022, twelve Saanen and four Nigerian Dwarf three-month-old castrated male goats were purchased and housed on concrete. After three days of acclimation, fecal samples were collected and animals were treated with a combination of levamisole (12 mg/kg), fenbendazole (10 mg/kg) and ivermectin (0.4 mg/kg). Fecal egg counts (FEC) were checked separately for each goat two weeks post-treatment by reading three Mini-FLOTAC® discs per animal, each with a detection limit of five eggs per gram (EPG). No eggs were detected, confirming the absence of strongyle egg excretion. Some animals also received ponazuril at 15 mg/kg to treat *Eimeria spp*. infections. After all goats were confirmed to be uninfected, they were moved to the pasture. FECs were performed weekly for two weeks using one Mini-FLOTAC® disc per animal, which remained negative (<5 EPG). The goats acclimated to the pasture for two weeks and then were infected orally with 2500 L3 larvae of *H. contortus* (TxPh2011-S). Fourteen days after administration of L3 larvae, the infections became patent in two animals, and eggs and larvae were isolated from their feces and saved in 70% ethanol. To contaminate the pasture with *H. contortus*, the goats grazed on pasture for seven additional weeks. Next, they were blocked by infection level (determined by FEC) and breed, and were randomly assigned to the control or treatment groups. The breed proportions were equal between the control and treated groups. The control group contained three Saanen goats and one Nigerian dwarf goat, and the treatment group contained nine Saanen and three Nigerian dwarf goats. The pasture was divided into three paddocks: a control paddock, a treated paddock, and an ungrazed buffer zone to prevent contact between groups and cross-pasture contamination. The control group paddock was approximately 2000 m^2^ (0.050 hectares/goat), the treated group paddock was approximately 6400 m^2^ (0.053 hectares/goat), and the buffer zone was approximately 2000 m^2^.

### 2.3 Treatment schedule

The treatment protocol was designed to select for genetic variants conferring fenbendazole resistance without rapid fixation of the *isotype-1 beta-tubulin* F200Y variant. Several measures were taken to prevent early fixation of F200Y. First, the pasture was deliberately inoculated with *H. contortus* before treatment to create refugia (a population of parasites that are not under anthelmintic selection). Second, subtherapeutic fenbendazole doses were designed to kill approximately 50% of the *H. contortus* population. Lastly, treatments were spaced approximately eight weeks apart, so the goats would become reinfected with *H. contortus* from the pasture. We expected that this strategy would generate mixed infections of the parasites that survived the treatments and from the refugia. Occasionally, the treatment schedule was adjusted in the interest of animal welfare. Based on seasonal transmission rates, Faffa Malan Chart (FAMACHA) scores, FECs, and treatments were spaced at larger or smaller intervals. Animals suffering from anemia, determined by a FAMACHA score of 4 or 5 and a hematocrit of 15% or lower were administered a salvage treatment with levamisole (12 mg/kg) and were temporarily removed from the pasture. Animals were permanently removed from the study if they became resistant to infection with *H. contortus* or developed health issues that prevented their participation in the study.

### 2.4 Choice of fenbendazole doses

An initial dose of fenbendazole was chosen based on a previously published *in vivo* fenbendazole selection protocol in sheep infected with a susceptible isolate of *H. contortus (Düwel, 1977)*. A target efficacy of 50% FECR was set to prevent population bottlenecks. Half the treatment group goats were given a test dose of 0.1 mg/kg, but no significant FECR was observed compared to the untreated goats (data not shown). Consequently, we increased the dose to 0.25 mg/kg for the initial treatment, which was increased throughout the study in response to reduced FECR.

### 2.5 Whole-genome sequencing (WGS)

Bulk DNA lysates were prepared from pools of 2000–5000 embryos or L3 larvae using a modified commercial kit (QIAamp® PowerFecal® Pro DNA Kit, Qiagen Inc., MD, USA). Briefly, aliquots of the specimens preserved in 70% ethanol were washed three times by centrifugation at 2500 g with lysis buffer (50 mM KCl, 10 mM Tris (pH 8.3), 2.5 mM MgCl2, 0.45% Nonidet P-40, 0.45% Tween 20, 0.01% (w/v) gelatin). The pelleted samples were re-suspended in a final volume of less than 250 μL lysis buffer. After transferring the samples to the PowerBead Pro tubes with 800 μL of solution CD1, they were placed in a thermomixer set at 65°C and shaking at 1000 rpm for 10 minutes. The protocol provided with the DNA kit user’s manual was then followed without modifications. DNA was eluted to a final volume of 100 μL and preserved at -80°C until further processing. DNA concentration was determined using the Qubit dsDNA Broad Range Assay kit (Invitrogen, Catalog #Q32853). Sequencing libraries were generated using NEBNext® Ultra™ II FS DNA Library Prep (New England Biolabs, Catalog #E6177L). Samples were sequenced at the Integrated Genomics Center (IGC) at Johns Hopkins University. All samples were sequenced on the NovaSeq X platform (paired-end, 150 bp reads).

### 2.6 Trimming and alignment of WGS

FASTQs were trimmed using *fastp* 0.20.0 default parameters to remove adapters and poor-quality sequences. Reads under 20 bp in length were discarded. Reads were aligned to the highest-quality *H. contortus* reference genome (PRJEB506) using *bwa mem* version 0.7.17-r1188 with default parameters. BAMs were sorted and indexed using *sambamba* version 0.6.6 with default parameters. Duplicates were marked with *Picard* version 2.20.6 and optical duplicates were removed. Individual BAMs from different sequencing runs were merged into a single BAM per sample using *samtools merge* version 1.15.1.

### 2.7 Filtering of samples and loci

A combined mpileup file was generated from the per-sample BAMs using *samtools mpileup* version 1.10. The mpileup was converted to a synchronized file using *population2* version 1.201-0, filtering out bases with a Phred Quality score below 20. Mean sequencing depth at each time point was calculated using *mosdepth* version 0.2.6. Insertion-deletion variants (indels) were marked using *popoolation2* version 1.201-0 *identify-indel-regions*.*pl*. Bases five nucleotides up or downstream of indels were removed using *popoolation2* version 1.201-0 *filter-sync-by-gtf*. Any time points with a mean genome-wide coverage below 10X were removed from subsequent analyses. Any locus with a coverage below 10X at any time point was also removed from subsequent analyses. Because differences in coverage can impact analyses, each locus was randomly downsampled to 10X using *popoolation2* version 1.201-0 *subsample-synchronized*.*pl*.

### 2.8 Diversity metrics and FST calculation

The fixation index (F_ST_) and nucleotide diversity (π) were calculated using the filtered 10X downsampled sync file. Both metrics were calculated for the entire genome in 100 kb windows, and on chromosome 1 in 10 kb windows for finer resolution. F_ST_ was calculated using *grenedalf fst* v0.6.3 with the *unbiased-nei* method and *--pool-sizes 3000*. π was calculated using *grenedalf diversity* v0.6.3 and *--pool-sizes 3000*. π values were normalized by dividing π for each window by the whole-genome median for that time point. The log_10_ (π ratio) for each window was calculated by dividing the normalized π value by the pre-treatment 2 π value for that window.

### 2.9 Defining the selected region

The 99th percentile of F_ST_ was calculated from the genome-wide 100 kb windows. Selected regions were defined as contiguous blocks of ten or more windows above the 99th percentile for F_ST_, with gaps of up to three windows tolerated.

## 3. RESULTS

### 3.1 Fenbendazole (FBZ) selection timecourse

A herd of 12 goats was infected with a BZ-susceptible isolate of *H. contortus* and provided ten subtherapeutic doses of FBZ, followed by a final, full dose. The dose for treatments 1, 2, 3, and 4 was 0.25 mg/kg, the dose for treatments 5, 6, 7, and 8 was 0.50 mg/kg, and the dose for treatments 9 and 10 was 0.75 mg/kg. After the ten dose subtherapeutic selection, the full, recommended dose of 5.0 mg/kg was used (Figure 1). The subtherapeutic selection took place over the course of 13 months. Egg collections were performed before and after each treatment, and given an identifier based on where they fell in the time course (*e*.*g*., Pre-1 was sampled before the first FBZ treatment, Post-1 was sampled after the first FBZ treatment). Eggs from all treated goats were pooled and sequenced together. Several time points had insufficient coverage to accurately estimate signatures of selection or allele frequencies. Time points were excluded from the genome-wide selection scans if they had below 10X coverage (Figure S1).

**Figure 1:**
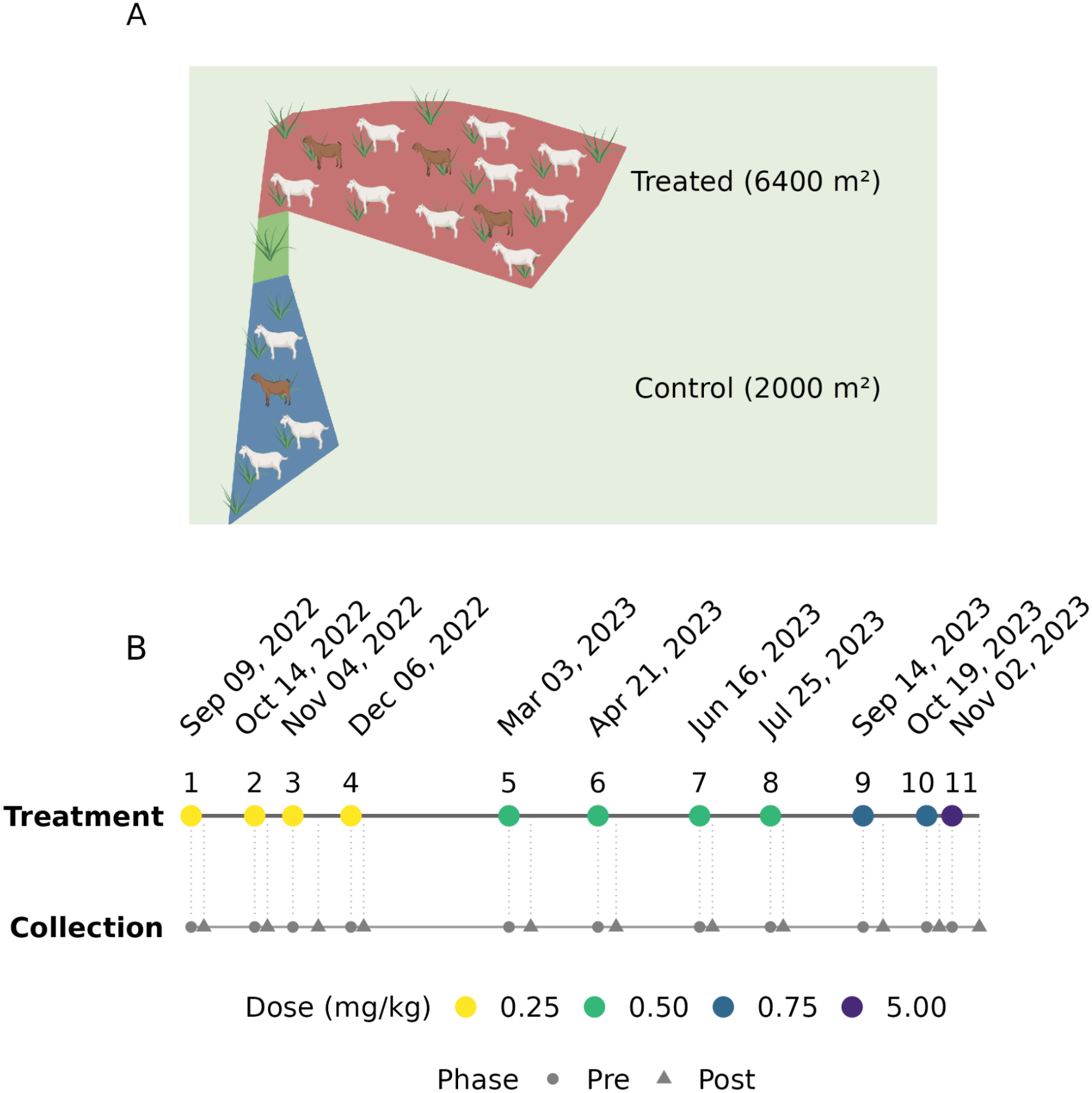
Experimental design and timeline. (A) Experimental design. Treated and control goats were housed in separate paddocks, with a buffer zone between them to prevent cross-contamination. The control group contained three Saanen goats and one Nigerian dwarf goat, and the treatment group contained nine Saanen and three Nigerian dwarf goats. (B). Experiment timeline. The goats were treated eleven times over 14 months. Pre-treatment collection time points are represented by circles, and post-treatment collections are represented by triangles.

### 3.2 The genomic region surrounding *isotype-1 beta-tubulin* displays signatures of selection

We wanted to identify genomic regions that become differentiated throughout the selection time course, because they likely contain variants that contribute to BZ resistance. The fixation index (F_ST_) measures genetic differentiation between two populations, and ranges from 0 (both populations have the same allele frequency) to 1 (two different alleles are fixed in each population). We calculated F_ST_ between the pre-treatment 2 time point, which is the earliest time point that passed the 10X coverage threshold, and all subsequent time points with greater than 10X sequencing coverage. Beginning at the pre-treatment 8 time point, we detected elevated F_ST_ on the left arm of chromosome 1, from 6.55 Mb to 8.25 Mb. The selected region widened throughout the duration of the experiment. At the final time point, the region spanned from 6.35 Mb to 8.85 Mb (Figure 2). As a complementary method to detect selection, we scanned the genome for regions with decreased genetic diversity (Figure S2). Loss of genetic diversity is a signal of positive selection, because as beneficial variants rise in frequency, the haplotypes that exclude them are lost. Because bottlenecks and drift can also reduce diversity genome-wide, the estimates were normalized. We calculated the nucleotide diversity (π) for each time point and then normalized the values to the whole-genome median π value for that time point. Next, each genomic window was compared to the pre-treatment 2 π value for that window. A region on the left side of chromosome 1 showed reduced π, which was not detected at time point Pre-3 or Pre-4, but was detected at Pre-8 and beyond. The region with elevated F_ST_ and the region with decreased π overlap with the *isotype-1 beta-tubulin* gene (Chr1:7027492-7031447) and represents a shared locus of selection (Figure 3). The genomic region that overlaps with *isotype-1 beta-tubulin* is the only area that showed signatures of selection beyond our threshold

**Figure 2:**
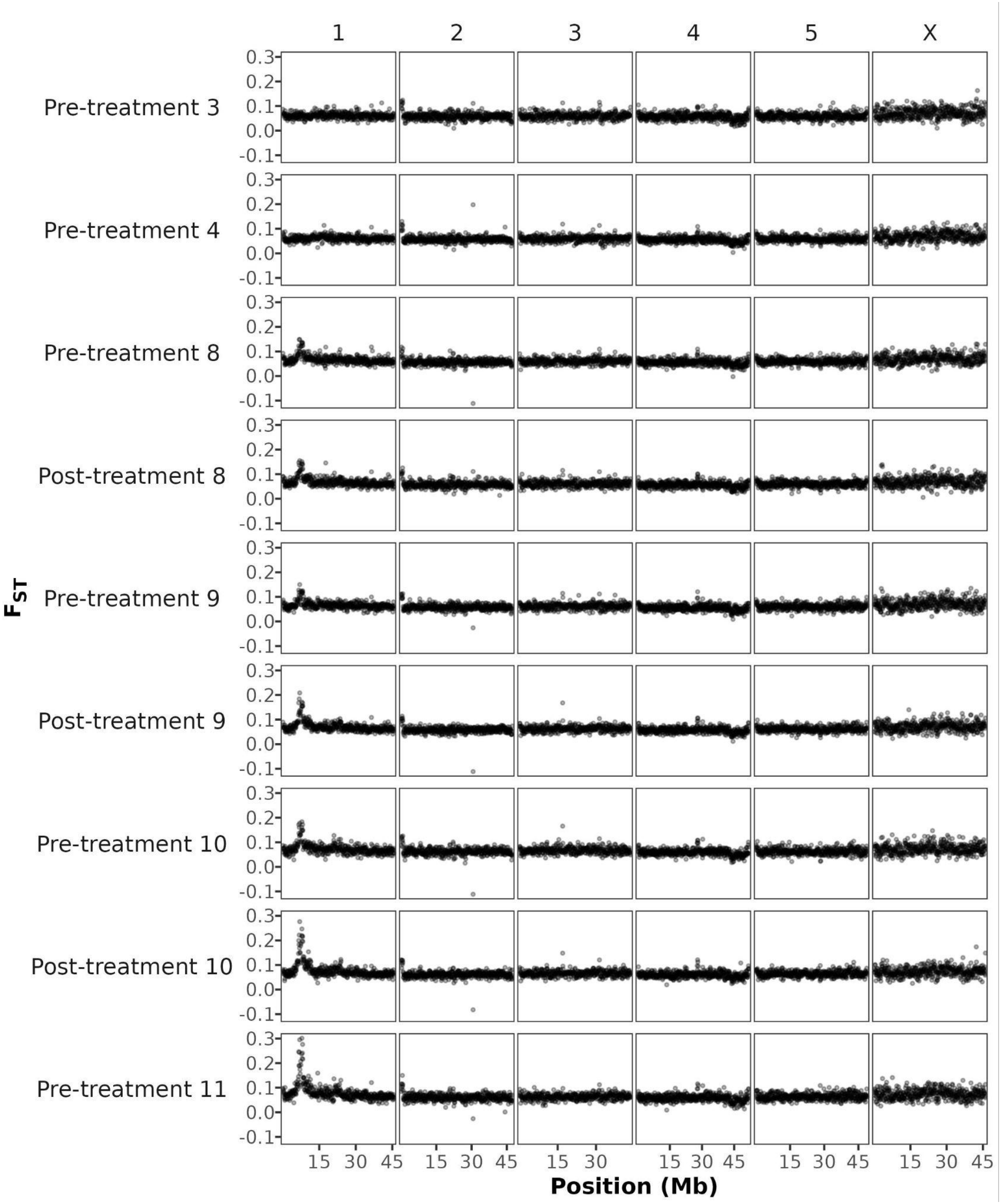
Genome-wide genetic differentiation over the course of fenbendazole selection. Each point represents the mean fixation index (F_ST_) for a 100 kb window. Each time point is compared to the Pre-2 time point.

**Figure 3:**
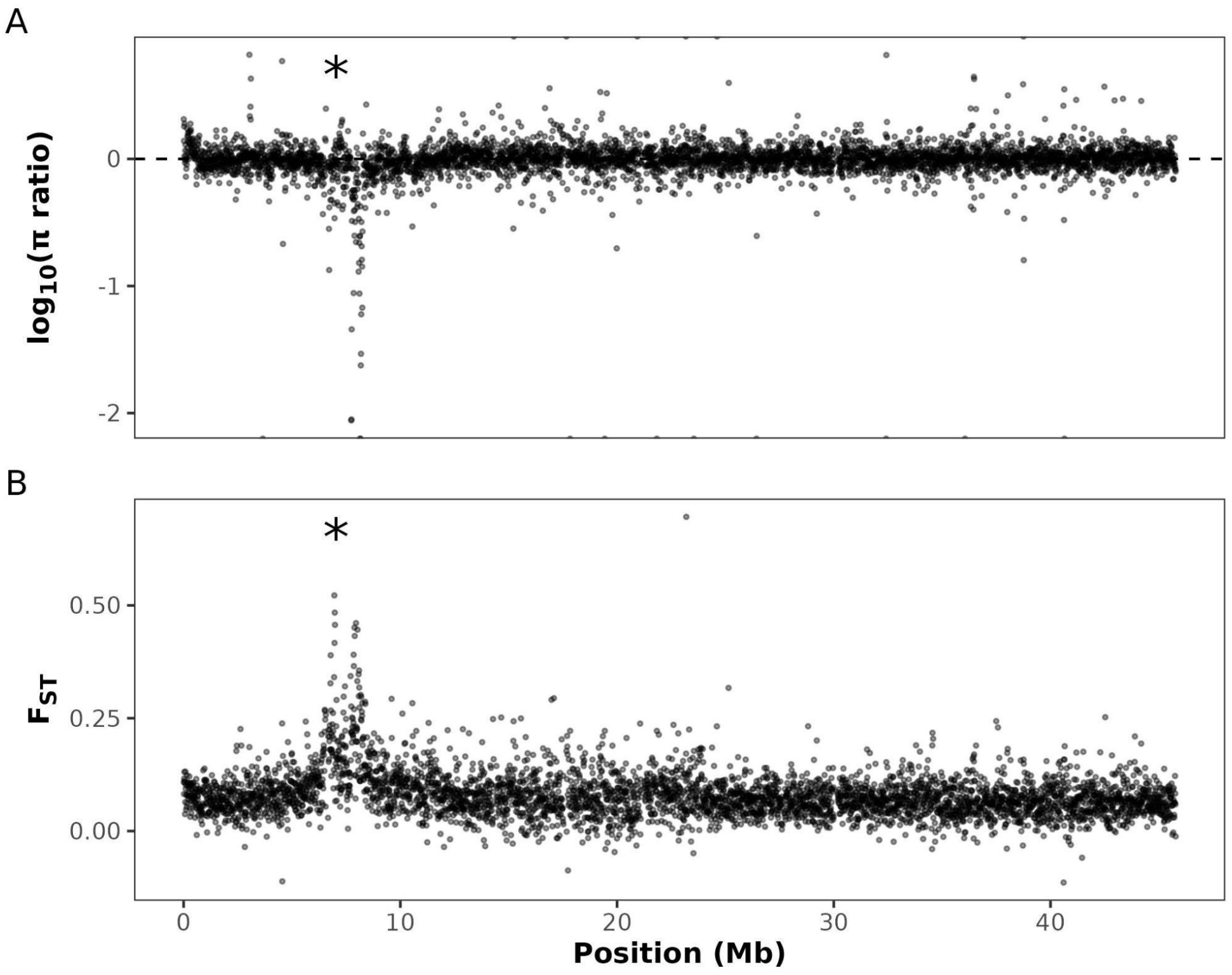
Signatures of selection surrounding the *isotype-1 beta-tubulin* locus. Diversity metrics calculated in 10 kb bins across chromosome 1 for time point Pre-11. Each point represents the mean value per bin. **(A)** Log10 (π ratio). The π value for each window was normalized to the sample’s genome-wide median π, then divided by the corresponding Pre-2 π value for that window. **(B)** The fixation index (F_ST_) between time point Pre-2 and Pre-11. The location of *isotype-1 beta-tubulin* is marked with an asterisk.

### 3.3 The F200Y variant of the *isotype-1 beta-tubulin* increased in frequency over the course of selection

We looked for the presence of known *isotype-1 beta-tubulin* resistance variants in our pooled WGS data. At the earliest time point that passed our 5X coverage threshold (Post-1, total reads = 8), the F200Y variant of *isotype-1 beta-tubulin* was not detected by WGS, but it was detected at the next time point (Pre-2, total reads = 15) at 13% frequency and increased to a frequency of 92% by the end of the subtherapeutic selection (Pre-11, total reads = 13). The other canonical resistance variants (F167Y and E198A) were not detected at any time point, nor were any other known resistance variants (E198I, E198K, E198L, or E198stop) (Figure 4A).

**Figure 4:**
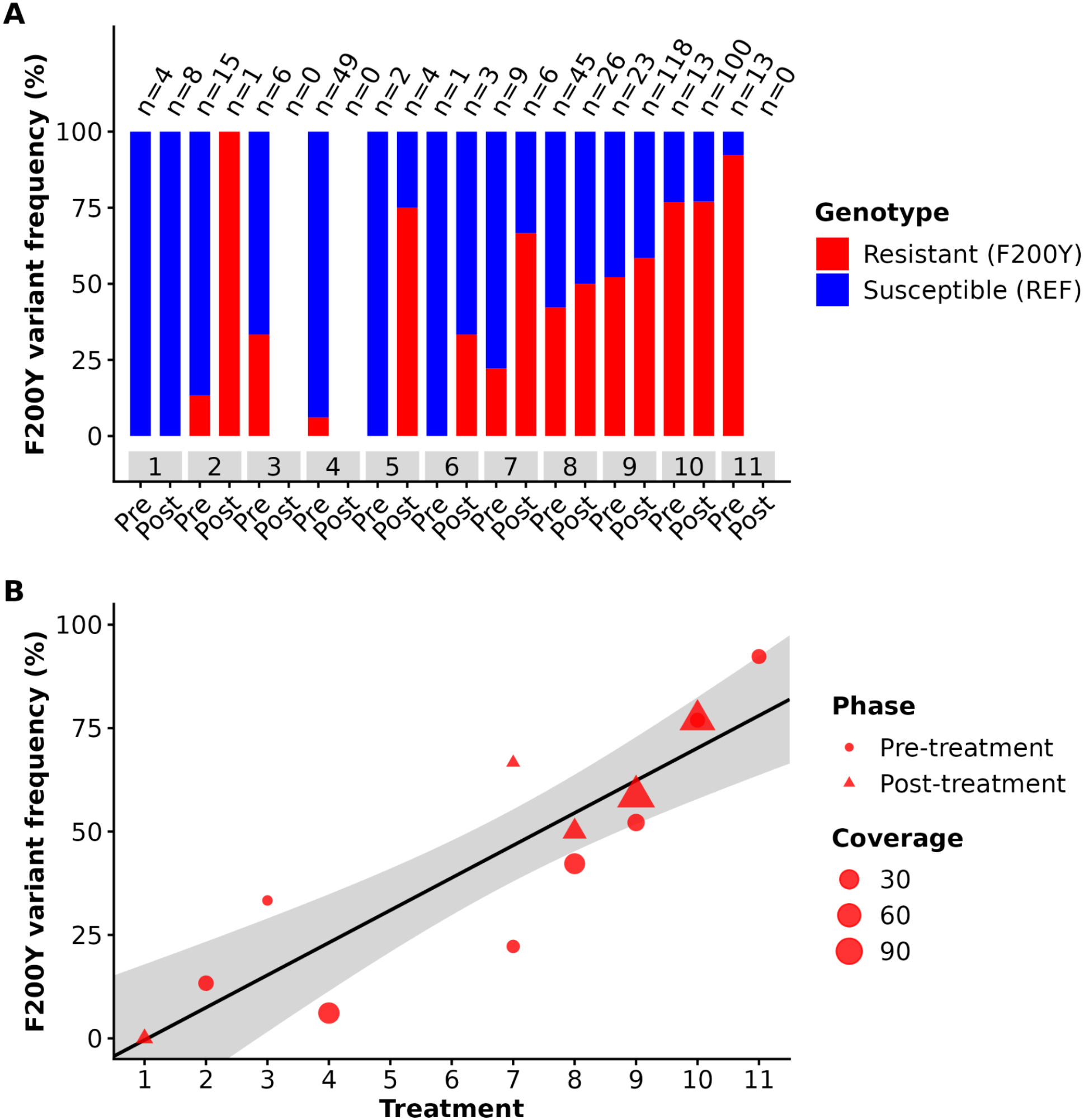
Frequencies of the F200Y variant of the *isotype-1 beta-tubulin* gene. (A) Bar plot of the F200Y variant frequency over time for all time points. The reference genotype is in blue, and the F200Y variant is in red. (B) Scatter plot of the F200Y variant frequency over time with best-fit line. Pre-treatment time points are displayed as circles, and post-treatment time points are displayed as triangles. Time points with fewer than five reads are not displayed.

## 4. DISCUSSION

We performed a 13 month FBZ selection trial, where *H. contortus*-infected goats were treated with increasing but subtherapeutic doses (0.25 mg/kg to 0.75 mg/kg, compared to the recommended dose of 5 mg/kg) of FBZ. We performed pooled WGS of each time point and scanned the genome for regions that showed signatures of selection. We found that the genomic region containing *isotype-1 beta-tubulin* was genetically differentiated and lost genetic diversity over the selection time course as compared to the baseline Pre-2 time point. Additionally, the canonical *isotype-1 beta-tubulin* variant F200Y rose in frequency to 92% over the course of the experiment. No other genomic regions displayed signatures of selection.

Despite differences in experimental design, our results closely match that Doyle *et. al*. 2022, who also identified a single locus under selection. Their study performed crosses between a susceptible and a multi-drug resistant isolate followed by a single, full dose of fenbendazole, whereas we used an initially susceptible isolate and increasing subtherapeutic doses. Even so, both studies found that the region surrounding *isotype-1* beta-tubulin was under selection. One notable difference is that they detected a marginal increase in F167Y after drug selection (from 14% to 20%), while we did not find F167Y at any time point. Other studies have found additional genomic regions under selection, including *isotype-2 beta-tubulin*, which has also been associated with high-level resistance in an *in vitro* selection experiment (Kwa et al., 1993; Wit et al., 2022). We did not find selection in the region surrounding the *isotype-2 beta-tubulin* gene, nor other genes which have been proposed as possible sources of non-target site resistance, like *Hco-gcy-12* or UDP-glycosyltransferase genes (Chen et al., 2025; Matoušková et al., 2018).

The TxPh-2011-S isolate was chosen because, based on the larval development assay, the isolate was phenotypically susceptible to BZs. Despite the F200Y variant being undetectable by WGS until Pre-2, it was detected at low frequency (1.9%) by amplicon sequencing of the TxPh-2011-S isolate. Another caveat of the experiment is that low sequencing coverage forced us to omit several time points from the study, including the time point prior to any drug treatment. Sequencing coverage was limited by the amount of high-quality DNA for short-read sequencing. Because the pre-treatment time point was lost, all comparisons are made to time point Pre-2, after the first dose of FBZ was administered. By WGS, the F200Y variant was already present at ∼13% frequency. The difference in F200Y frequency between the Pre-1 amplicon sequencing and the Pre-2 could represent a real change following selection or might represent noise that comes from low sequencing coverage.

No regions outside *isotype-1* b*eta-tubulin* displayed signatures of selection. Several plausible explanations exist. First, the isolate might lack standing *isotype-1 beta-tubulin* independent genetic variation that confers resistance. Second, the subtherapeutic selection regime might not have progressed far enough to select for additional variants. Third, the low sequencing coverage and gaps in the time course might have limited the power to detect additional regions under selection.

To improve our ability to detect resistance variants outside of beta-tubulin genes, several measures could be taken. First, a selection experiment could be performed with a new, truly susceptible *H. contortus* isolate that lacks canonical resistance variants. The presence of the F200Y variant in the isolate prior to the start of the experiment might have reduced selection pressure on other loci, if they are present. Sampling additional susceptible isolates also improves the likelihood that beta-tubulin-independent resistance variants will be present as standing genetic variation. Truly susceptible isolates would likely come from wild ruminant hosts without access to shared pasture, because of the widespread history of BZ treatment on farms. To confirm true susceptibility, replicated amplicon sequencing of the *isotype-1 beta-tubulin* locus would be performed across a large population sample. Second, lengthening the selection timeframe with continuing dose increases would improve our ability to detect loci containing variants that increase resistance incrementally, rather than just large effect loci like *isotype-1 beta-tubulin*. Third, collecting more high-quality DNA from each time point would provide more material to achieve high sequencing coverage, which would reduce noise and improve resolution. Fourth, increasing the number of infected goat populations would allow a replicated experiment where any newly detected loci could be compared across treatment groups, to distinguish selection from drift, which can look similar. Fifth, pairing WGS sequencing with *in vitro* response assays that measure resistance (egg-hatch assays and larval development assays) would allow us to correlate variant frequency changes to phenotypic changes in resistance.

## DATA AVAILABILITY

Raw sequencing reads are deposited at the NCBI under PRJNA1559015. Scripts used for analyses and visualization are available on the GitHub repository: https://github.com/AndersenLab/H_contortus_selection_MS.

## ACKNOWLEDGEMENTS

We would like to thank the members of the Andersen Laboratory for support in preparing the manuscript. Additionally, we would like to thank the Wellcome Sanger Institute and WormBase ParaSite for offering the *H. contortus* genome (PRJEB506) to the research community. This research was funded by the National Institutes of Health award R01AI153088 (ECA).

## Notes

https://github.com/AndersenLab/H_contortus_selection_MS

https://www.ncbi.nlm.nih.gov/bioproject/PRJNA1559015

### Competing Interest Statement

The authors have declared no competing interest.

