## Supplemental figures for "Subtherapeutic fenbendazole treatment rapidly selects for the F200Y variant of the *isotype-1 beta-tubulin* gene in *Haemonchus contortus*"

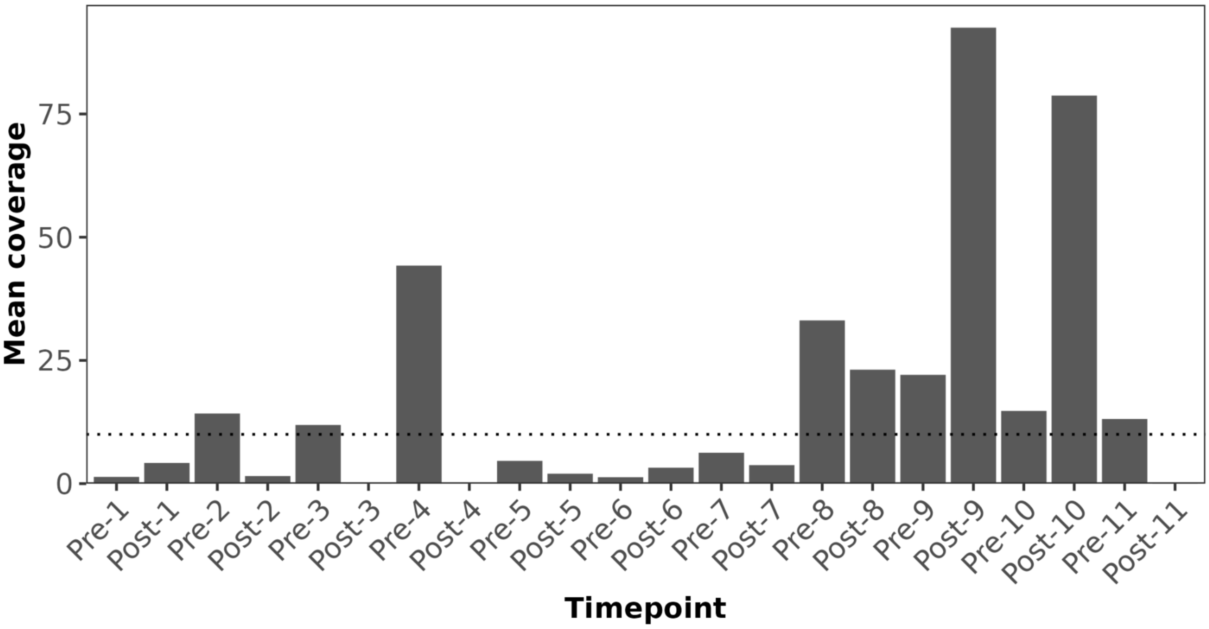


**Figure S1: Mean genome-wide sequencing coverage of samples.** Samples below 10X coverage (dashed line) were excluded from the $\log_{10}(\pi \text{ ratio})$ and $F_{ST}$ calculations.

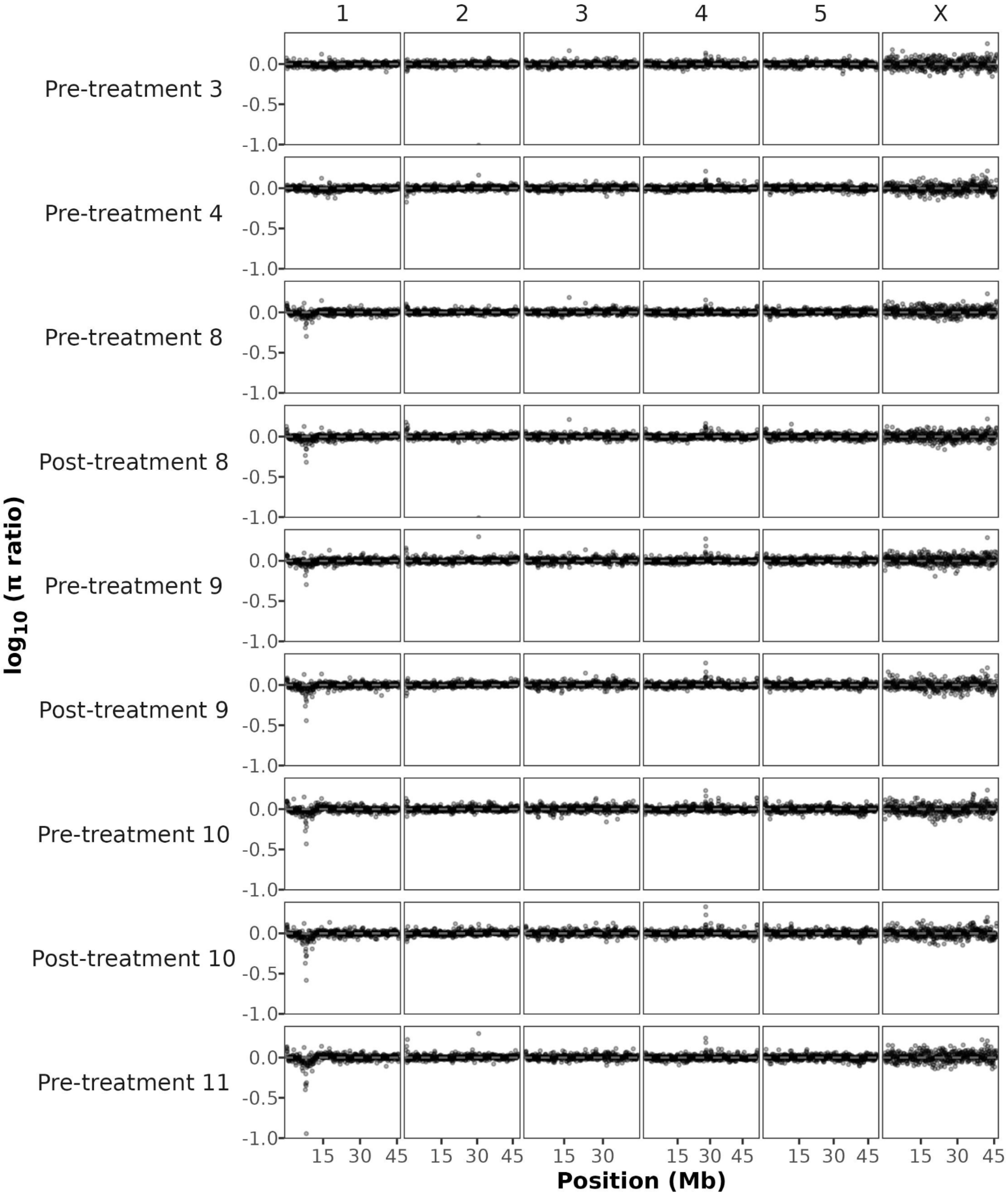


**Figure S2: $Log_{10}$(π ratio) following nine subtherapeutic fenbendazole treatments:** Ratio of nucleotide diversity (π) calculated for nine time points. The π value for each 100 kb window was normalized to the sample’s genome-wide median π, then divided by the corresponding Pre-treatment 2 π value for that window.

**Table S1: Frequencies of the F200Y variant of the *isotype-1 beta-tubulin* gene, displayed in Figure 4.**

| Time point | Coverage | F200Y reads | Reference reads | F200Y frequency (%) |
| --- | --- | --- | --- | --- |
| Pre-treatment 1 | 4 | 0 | 4 | 0 |
| Post-treatment 1 | 8 | 0 | 8 | 0 |
| Pre-treatment 2 | 15 | 2 | 13 | 13.33 |
| Post-treatment 2 | 1 | 1 | 0 | 100 |
| Pre-treatment 3 | 6 | 2 | 4 | 33.33 |
| Post-treatment 3 | 0 | 0 | 0 | NA |
| Pre-treatment 4 | 49 | 3 | 46 | 6.12 |
| Post-treatment 4 | 0 | 0 | 0 | NA |
| Pre-treatment 5 | 2 | 0 | 2 | 0 |
| Post-treatment 5 | 4 | 3 | 1 | 75 |
| Pre-treatment 6 | 1 | 0 | 1 | 0 |
| Post-treatment 6 | 3 | 1 | 2 | 33.33 |
| Pre-treatment 7 | 9 | 2 | 7 | 22.22 |
| Post-treatment 7 | 6 | 4 | 2 | 66.67 |
| Pre-treatment 8 | 45 | 19 | 26 | 42.22 |
| Post-treatment 8 | 26 | 13 | 13 | 50 |
| Pre-treatment 9 | 23 | 12 | 11 | 52.17 |
| Post-treatment 9 | 118 | 69 | 49 | 58.47 |
| Pre-treatment 10 | 13 | 10 | 3 | 76.92 |
| Post-treatment 10 | 100 | 77 | 23 | 77 |
| Pre-treatment 11 | 13 | 12 | 1 | 92.31 |
| Post-treatment 11 | 0 | 0 | 0 | NA |
